# DENV NS1 protein drives activation of hepatic stellate cells and reduces their vascular support in 2D and 3D assays

**DOI:** 10.64898/2026.12.02.770776

**Authors:** Fatima Abukunna, Justin Duruanyanwu, Matthew Sherwood, Gillian Wallis, Robert Lees, Sarah Needham, Michael Hirsch, Finn Wostear, Miao Jiale, Derek Warren, Carina Dunlop, Kevin Maringer, Paola Campagnolo

**Affiliations:** School of Biosciences, Faculty of Health and Medical Sciences, University of Surrey, Guildford, Surrey, United Kingdom; Bioimaging and Flow Cytometry Core Facility, Faculty of Health and Medical Sciences, University of Surrey; Science and Technology Facilities Council, Oxfordshire, United Kingdom; School of Pharmacy, University of East Anglia, Norwich, United Kingdom; Department of Mathematics, University College London, London, United Kingdom; The Royal Veterinary College, London, United Kingdom; The Pirbright Institute, Pirbright, United Kingdom

## Abstract

Dengue virus (DENV) is a global public health concern affecting 100 countries worldwide, with over 4 million dengue cases and 3,000 dengue-related deaths reported in 2025 and increasing geographical distribution due to climate change.

Liver complications are reported in 60–90% of cases of dengue fever cases, and are particularly acute in severe dengue, a relatively uncommon but potentially deadly and difficult to prognose form of the disease, which is characterised by widespread vascular dysfunction, bleeding and serum extravasation. While ischemic damage, bleeding and fluid accumulation have been reported in the liver of severe dengue patients, the underlying mechanism of liver vascular dysfunction in severe dengue has not been fully elucidate.

By co-culturing microvascular liver sinusoidal endothelial cells (LSEC) and pericytes (hepatic stellate cells (HSC) in 2D and 3D systems, we assessed the changes in phenotype and function upon challenge with DENV-2 secreted protein NS1. Our results suggest that liver dysfunction in severe dengue may be associated with a phenotypic switch in HSCs profile to an activated state, resulting in a reduction in their support of crucial LSEC functions. Indeed, co-culture with HSCs increased the LSEC barrier function in a trans-epithelial electrical resistance assay and facilitate LSECs tube formation in an angiogenesis assay. However, these supportive functions were impaired in the presence of DENV-2 NS1, resulting in increased endothelial permeability and reduced angiogenesis. Live and dead assay showed that these effects are not attributable to a change in HSC viability.

The treatment of HSC monocultures with DENV-2 NS1 increased proliferation, motility, and differentiation markers expression (SMA and Collagen-1) while it did not change contractility, suggesting the transition to an activated state. In a 3D spheroid co-culture model, RNA sequencing of the HSC and LSECs-HSCs spheroid model treated with DENV-2 NS1 indicated alterations in genes related to the extracellular matrix and cell adhesion.

The findings highlight the importance of microvascular pericytes in dengue-related liver complications and suggest these cells as potential new targets for biomarker and therapy development aimed at predicting and treating severe dengue.

## Introduction

Dengue virus infection is the most prominent mosquito-borne viral disease with more than 400 million cases reported per year across 110 affected countries, classing dengue as a top health threat globally (WHO 2025, Bhatt et al 2013). The disease is caused by four distinct but closely related virus serotypes DEN-1, DEN-2, DEN-3 and DEN-4 and presents with wide clinical spectrum ranging from mild febrile illness to severe dengue, the latter characterised by body-wide haemorrhage and plasma leakage, occasionally and unpredictably resulting in life-threatening hypovolemic shock and organ failure (Daniel et al 2002, Alexander et al, 2011). The involvement of liver is one of the common features of dengue, resulting in increased circulating liver enzymes, hepatocellular injury and hepatic dysfunction in up to 90% of severe cases (Teerasarntipan et al 2024, Ling et al 2007, Samanta and Sharma 2015) Hepatic sinusoids were infiltration and hemorrhagic congestion and free collagen filaments were observed in liver section of DENV-3 infected patient (Basílio-de-Oliveira et al 2005). Histopathological analysis live samples of patients who died due to infection and complications of dengue fever (DF) showed cell swelling, endothelial alterations, apoptosis, and microvesicular steatosis (Ribeiro et al 2023).

Dengue-associated vascular leakage, which typifies severe dengue, is a complicated and multifactorial process that involves activation of the immune system, cytokine release and endothelial dysfunction (Appanna et al 2012). Even though the endothelial cells have been studied extensively in the pathology of severe dengue (Peyrefitte et al 2006, Puerta-Guardo et al 2019 & 2022, Calderón-Peláez et al 2022), less attention has been given to the role of perivascular cells in maintaining vascular integrity (Cheung 2020). Our previous work demonstrates that pericytes are essential in maintaining crucial endothelial functions such as barrier formation and angiogenesis, and that pericyte support is impaired following in the context of haemorrhagic viral diseases (Campagnolo 2010, Cheung 2020, Brown 2026).

Hepatic stellate cells (HSCs) reside within the perisinusoidal space of Disse and act as liver-specific pericytes that provide dynamic, context-dependent structural and functional support to liver sinusoidal endothelial cells (LSECs) in physiological and pathological states. Under homeostatic conditions, quiescent HSCs extend branching cytoplasmic processes around the sinusoidal endothelium—which lacks a continuous basement membrane—to physically stabilise the microvascular wall, maintain normal extracellular matrix (ECM) composition, and regulate sinusoidal lumen diameter and low-pressure hepatic blood flow. (Friedman et al. 2008, Hellerbrand et al. 2013 and Kostallari and Shah 2019, Kordes 2021).

In pathological conditions, HSC can undergo phenotypic transformation into activated fibroblast-like cells which produce extracellular matrix, express increased contractile proteins, and present increased migratory and contractile capacity (Gandhi 2017, Schinagl et al 2021, Zhang et al 2021, You et 2023). This phenotype is associated with tissue remodelling and fibrogenesis in diseases such as such as viral hepatitis and liver fibrosis (Friedman 2008, Hintermann 2016, Amin 2022). Despite the recognised centrality of liver dysfunction in dengue fever and severe dengue, the role of hepatic stellate cells in dengue-dependent liver microvascular dysfunction is not known. Here we show that DENV-2 NS1 activates HSC, leading to a defective support of endothelial cell function, as evidenced by advanced 2D and 3D functional co-culture assays, providing a novel cellular mechanism for the observed clinical phenotype

## Material and Methods

### LSEC and HSC culture

Liver sinusoidal endothelial cells -LSECs (P10652, Innoprot Derio, Spain) were grown to 85-90% confluency in Endothelial Cell Medium; (ECM, P60104, Innoprot) in culture plates precoated with 15 µg/mL Bovine Plasma Fibronectin (P8248 Innoport). The LSEC were maintained in their media and were passaged every 3-5 days at 1:2 up to 1:4 ratio using trypsin (T4049 Merck) diluted 1:2 with 1x PBS (VWR 392-0442). LSECs were used between passages 3–8. Human hepatic stellate cells-HSCs (HP-FS from Zen-Bio Durham, NC USA) were cultured to 85-90% confluency in Human Stellate Growth Medium (HSGM-500, Zen-bio), in culture plates precoated 50 µg/mL rat tail collagen I (CLS354236, Corning®). HSCs used between passages 2–5.

### Permeability Assay

Trans endothelial/ electrical resistance TEER assay was performed using the EVOM system (World Precision Instruments, Sarasota, FL, USA). HSCs were seeded in a 24-well plate at 1.5 × 10^4^ cells/well coated with 50 µg/mL rat tail collagen I (CLS354236 Corning-Loughborough) for 1 hour at room temperature in 1.3 mL HSC media, and incubated for 24 h. LSECs were seeded at 5 × 10^4^ cells/well on Transwell inserts (Greiner Bio-One Ltd, Gloucestershire, UK) coated overnight at 37 °C with 15 µg/mL bovine serum fibronectin (P8248 Innoport Derio, Spain) in 200 µL of LSEC medium, and allowed to form monolayers over 28 h. For co-cultures, following forming a monolayer, the HSC media was replaced with LSEC media and LSEC-containing inserts were transferred and placed on top of the HSC-containing wells. LSEC monocultures were similarly transferred and placed on wells without HSC. Both cells were treated with a final concentration of 1 µg/mL DENV-2 NS1 (DENV-2 NS1 PROTEIN; HEK293 from Native Antigen #DENV2-NS1-100 in DPBS). TEER was measured at times indicted using an EVOM volt-ohm-meter (Word Precision Instrument). Absolute TEER was calculated by subtracting the blank (cell-free insert) and multiplying by surface area of the insert. Relative TEER values were normalised to untreated endothelial cell monocultures at each corresponding time point.

### Cell viability

HSC and LSEC were seeded in 96-well plates at a density of 12.5 x 10^3^ cells/well (4:1 ratio LSEC: HSC) and incubated for 24 hours at 37°C and 5% CO_2_. Cells were treated with 1µg/mL DENV-2 NS1 for 24 hours and stained with calcein AM (10 mM) and EtBr (2 mM) in medium for 30 min at 37°C. The positive control for the EtBr staining was cells fixed with 4% paraformaldehyde for 15 min and stained as described above. 2-3 images per well were acquired at 10X magnification using a Nikon Eclipse TS2 microscope (Nikon, The Netherlands).

### Angiogenesis assay

45 μl per well of basement membrane matrix (Geltrex®, Gibco) was added to a 96-well plate placed on ice. The plate was transferred to 37 °C incubator for 30 min, allowing the matrix to solidify. A total of 25k cells per well were seeded on top of Matrigel; the co-culture wells were 4:1 LSEC: HCS with the same seeding density. The cells were treated with final concentration of 1µg/mL DENV-2 NS1 or left untreated for 6 h in a 37 °C incubator with 5% CO_2_ and then 2-3 bright-field images were acquired at 4X magnification using a Nikon Eclipse TS2 microscope (Nikon, The Netherlands). Images were quantified using Fiji software (version 2.1.0) with the CMP vascular analyser macro plugin Images were analysed using ImageJ 1.53c (https://imagej.net/ij/). Four independent experiments were conducted, each with three technical replicates. Results were normalised to the mean of the untreated controls. Segment width was quantified manually as described previously (Cheung 2020).

### Immunocytochemistry of the 2D HSC culture

HSCs were seeded on glass coverslips previously coated with collagen-1 and cultured to confluency. Cells were washed with PBS and fixed with 4% paraformaldehyde (PFA) for 10 min at room temperature and then permeabilized with 0.02% Triton-X100 for 10 minutes and blocked with 10% goat serum (G9023-Merck) in PBS for 30 min. After blocking, the cells were incubated at 4°C overnight with the primary antibodies: rabbit anti-human COL1A1 (1:200 COL1A1 Polyclonal Antibody 13473727 Invitrogen Loughborough UK), mouse anti-human Smooth Muscle Actin (SMA, clone 1A4, MA511547 Invitrogen™). After overnight incubation, primary antibodies were washed with PBS three times and the appropriate secondary antibodies were added for 1 h at room temperature in the dark: anti-mouse Alexa Fluor-488 (Thermo Fisher: A-11001) and anti-rabbit (GOAT ANTI-RABBIT IGG ALEXA FLUOR(R) 568: Thermo Fisher #A-11011) secondary antibody (1:500, Thermo Fisher Scientific, Carlsbad, USA). The secondary antibodies were washed with PBS three times. The slides were then incubated with the nuclear stain DAPI (cat# D9542, Merck) at 1:1000 dilution for 10 min and mounted using mounting medium (Invitrogen™ Fluoromount-G™ Mounting Medium-00495802). The samples were imaged using a laser confocal microscope (ZEISS LSM 980 with Airyscan 2; Carl Zeiss, Jena, Germany).

### Cell viability- MTT assay

HSC were seeded in a 96-well plate at a seeding density of 1 x 10^4^ cells per well. After 24 hours, the media was removed, and DENV-2 NS1 treatments were added in quadruplicate along with 10% DMSO as negative control. After a further 24 hours, the media was once again removed, and 100 µl of 500 µg/ml MTT (MTT Cell Proliferation Assay-10009365, Cayman Chemical, Ann Arbor-USA) was placed in each well, and the plate was left in a 37°C incubator for four hours. After incubation, 100 µl of MTT solvent was added to each well, with the plate placed on a shaker at 100 rpm for 15 minutes. The plate was then left in a 37°C incubator overnight to solubilise the formed crystals. Absorbance was measured at 570 nm, using a SpectraMax ID3 spectrophotometer (Molecular Devices). To calculate the relative absorbance, the absorbance of the blank wells (i.e. no cells) was subtracted from all wells, and treated values were normalised against the mean absorbance of untreated wells.

### Cell motility

For random motility HSCs were seeded at low density in 6-well plates (Sarstedt), treated with DENV-2 NS1 or TGFβ (TGFβ1: 100-21-10UG Peprotech), and imaged in phase contrast using Zeiss microscope at 20X objective. The images were taken every 10 minutes for 12 h and were exported as AVI-files “as displayed” without compression. Image series were further processed for cell motility analysis using celltraxx plugin tool (Holme et al 2023).

### Traction Force Microscopy

Hydrogels were made as before (Minaisah, 2016). In brief, 15 mm coverslips were activated with (3-Aminopropyl) triethoxysilane for 2 min, washed 3x in dH_2_O, and fixed in 0.5% glutaraldehyde for 40 min. Coverslips were washed three times in dH_2_O and air-dried. A 12 kPa polyacrylamide hydrogel mix (7.5% acrylamide, 0.15% bis-acrylamide in water) was mixed with 10% APS (1:100) and TEMED (1:1,000) with 0.5 µm red fluorescent FluoSpheres (1:1,000). A volume of 50 µl was added to a conventional microscopy slide and covered with an activated coverslip. The 12 kPa hydrogel was removed, placed in a 12-well plate, washed 3x with dH_2_O, and crosslinked with 1:3,000 sulfo-SANPAH under UV illumination (365 nm). After washing with PBS, hydrogels were functionalised with 50 µg/mL rat tail collagen I (CLS354236 Corning®) for 1 h at room temperature.

HSCs were seeded onto the 12 kPa hydrogels for 24hrs and cultured in DENV-2 NS1- or TGFβ-containing media or in standard media, with the latter serving as the untreated control for extra 24hrs. A Zeiss Axio Observer live cell imaging device was used to acquire 20x magnification photos at two photos every second for 15 minutes. TFM was done in real time or as an end point experiment, capturing images before and after cell lysis with o.5% Triton X-100. ImageJ StackReg plugin tool was used to correct drift and calculate traction force by measuring FluoSphere displacement. Bead displacement was measured using the first and last video images (Tseng 2012). The traction map was then overlayed with the cell picture, marking the cell traction region with a ROI, and extracting the traction forces in each pixel with the save XY coordinate function in FIJI segmented the cell region (Porter 2020).

### Spheroids preparation

HSCs and LSECs were cultured to confluency and then trypsinized (Trypsin T4049 Merck) and counted using trypan blue (T10282 Invitrogen). A total of 50k cells at 4:1 ratio LSEC:HSC were seeded in each well of a BIOFLOAT™ 96-well (U-bottom) plate, using 100µl per well of LSEC media. The plates were maintained at 37°C in 5% CO_2_ incubator overnight to enable spheroids formation. Following 24 hours in culture, the spheroids were treated with DENV-2 NS1 (DENV-2 NS1 PROTEIN (HEK293) from Native Antigen (DENV2-NS1-100 in DPBS) at 1µg/ml or with fresh medium as control. The spheroids were incubated for further 24 hours before proceeding to downstream analysis.

### Live imaging of 3D spheroids

Cells were pre-stained before spheroids formation step; LSEC were stained with CellTracker™ Red (CMTPX C34552, Invitrogen) and HSC were stained with CellTracker™ Green (CMFDA C2925, Invitrogen). DRAQ5™ Fluorescent Probe Solution (5 mM), a live far-red DNA stain, was used to counterstain nuclei of both LSEC and HSC. Cells were incubated for 24 hrs to form spheroids described before and imaged over 24 hours with 2 hours interval using a laser confocal microscope (ZEISS LSM 980 with Airyscan 2; Carl Zeiss, Jena, Germany).

### Spheroids immunostaining

At the end of 24 hours DENV-2 NS1 treatment, the spheroids were washed twice with PBS, fixed with 4% paraformaldehyde (PFA) for 10-30 min at room temperature, permeabilized with 1% Triton-X100 for 30-60 minutes and blocked with 10% goat serum (G9023-Merck) in PBS for 30 minutes. The spheroids were then incubated at 4°C overnight with the primary antibodies: mouse anti-human VE-cadherin (1:100, cat# sc-9989, Santa Cruz Biotechnology, Dallas, TX, USA), rabbit anti-human Zona Occludens 1 (ZO-1) (1:150, ZO-1 Polyclonal antibody 21773-1-AP, Proteintech: Manchester, UK), rabbit anti-human COL1A1 (1:200 COL1A1 Polyclonal Antibody 13473727 Invitrogen Loughborough UK), mouse anti-human Smooth Muscle Actin (SMA, clone 1A4, MA511547 Invitrogen™). After overnight incubation, primary antibodies were washed with PBS three times and the appropriate secondary antibodies were added for 1 h at room temperature in the dark: anti-mouse Alexa Fluor-

488 (Thermo Fisher: A-11001) and anti-rabbit (GOAT ANTI-RABBIT IGG ALEXA FLUOR(R) 568: Thermo Fisher #A-11011) secondary antibody (1:500, Thermo Fisher Scientific, Carlsbad, USA). The secondary antibodies were washed with PBS three times. Stained spheroids were cleared using FunGi (Table-1) (van Ineveld et al 2022) and imaged using confocal ZEISS LSM 980 with Airyscan 2 (Carl Zeiss, Jena, Germany).

### Light-sheet image acquisition and analysis

Images of spheroids were acquired using Leica Light Sheet microscope. Following treatment, fixation and staining, the spheroids were cleared by immersed in FunGi a glycerol-fructose containing solution (Table-1) before imaging. U-shaped glass capillary with 4mm wide, 1.5mm thick, 20mm long were mounted to glass-bottomed dishes by glue and filled with 1% agarose. Following the solidification of the agarose; the spheroids were placed on top and 2-5µl of agarose were added on top to glue it to the agarose. The dishes then were fill with FunGi solution (Table-1) and kept overnight at 4C°. A Leica SP8 Digital Light Sheet microscope was used to acquire high resolution image. Imaging was performed using a 5x magnification objective (HC PL FLUOTAR 5x/0.15 IMM including BABB; Leica) with 7.8 mm TwinFlect mirrors (Leica) mounted to direct the light sheet across the sample. A series images of 200-500 slices stacks were created, and the pixel size was 0.225 μm in the x and y dimensions and 3.5 μm in the z dimension.

### RNA-Sequencing and analysis

Spheroids were cultured for 24 h and then treated with DENV-2 NS1 for further 24 hours. Following treatment, total 2-4 spheroids were pooled together per replicate, and RNA was extracted using the Direct-zol RNA Microprep Kits (Zymo Research, cat# R2060), following the manufacturer’s instructions. Bulk mRNA sequencing was performed by Novogene (UK) Company Limited. The experimental procedure for transcriptome sequencing includes sample quality control using Agilent 5400, library preparation using a kit with poly-T oligo-attached magnetic beads, cDNA synthesis, and quality control were assessed using Qubit and real-time PCR. Sequencing using Illumina technology with a "Sequencing by Synthesis" method. The bioinformatics analysis pipeline involves data quality control with fastp software, reads mapping with HISAT2 (v 2.2.1), and gene expression quantification using featureCounts (v 2.0.6). Differential expression analysis is conducted with DESeq2 (v 1.42.0) or edgeR (version 4.0.16), and enrichment analyses are performed using clusterProfiler (v 4.8.1). Additional analyses include GSEA, PPI analysis via STRING, alternative splicing with rMATS (v 4.3.0), SNP analysis using GATK (v 4.1.1.0), and fusion gene detection with STAR. Raw RNA-Seq gene counts were batch corrected using ComBat-seq (Zhang 2020), and differential gene expression analysis comparing NS1 treatment against vehicle control was performed using DESeq2 (N = 3) (Love 2014). Principal component analysis (PCA) was performed in R on batch-corrected data and plotted in GraphPad Prism version 10.4.1. Differentially expressed genes (DEGs) were submitted to DAVID (Sherman 2021) for functional enrichment analysis to identify significantly enriched KEGG pathway terms following NS1 treatment. Significant terms were plotted using ggplot in R. Significantly DEGs and enriched KEGG pathways were adjusted for multiple hypothesis testing using the Benjamini and Hochberg method (*p* < 0.05).

### Statistical analysis

Statistical analyses were performed using Prism software version 10.0 (GraphPad Software, San Diego, CA, USA). All data was tested using the D’Agostino-Pearson omnibus, passing the normality test. Data are presented as mean ± standard of mean, and statistical significance was set at p < 0.05. Comparisons between two groups were assessed using two-way unpaired Student’s t-test. Comparisons involving more than two groups or multiple factors were assessed using one or two-way ANOVA followed by Bonferroni post-test for individual comparisons.

## Results

### DENV-2 NS1-induced liver sinusoidal endothelial cell hyperpermeability worsens in co-culture with hepatic stellate cells

We established a non-contact co-culture model of liver sinusoidal endothelia cells (LSEC) and hepatic stellate cells (HSC) and compared the effect of DENV-2 NS1 treatment with single cultures of LSEC. Our previous data proved that DENV-2 NS1 contributes to increase of permeability in endothelial-pericytes contact and non-contact co-cultures (Cheung 2020, Brown 2026), here we aim at assessing the role of pericytes in liver-specific microvascular permeability assay. Trans-endothelial electrical resistance (TEER) measurement confirmed that HSCs strengthen and support the LSECs’ barrier integrity with significant >50% increase compared with LSEC monoculture (Figure 1A). Treatment DENV-2 NS1 protein for 24 h resulted in reduction in the barrier integrity in monocultures of LSECs, confirming previous published reports (Puerta-Guardo et al 2022) as well as in the co-cultures (Figure 1A). Interestingly, the magnitude decreases of the barrier integrity in the NS1 treated co-cultures is significantly higher, as compared with the LSEC only (Figure 1B). We next wanted to determine whether the reduction of barrier integrity following NS1 treatment is due to toxicity or cell death. We assessed the cell viability using live and dead assay in monoculture of LSEC and co-cultures and excluded any effect of NS1 treatment on viability (Figure 1C). These results suggest a key role of perivascular cell dysfunction in NS1-mediated hyperpermeability in the context of liver tissue.

**Figure 1.**
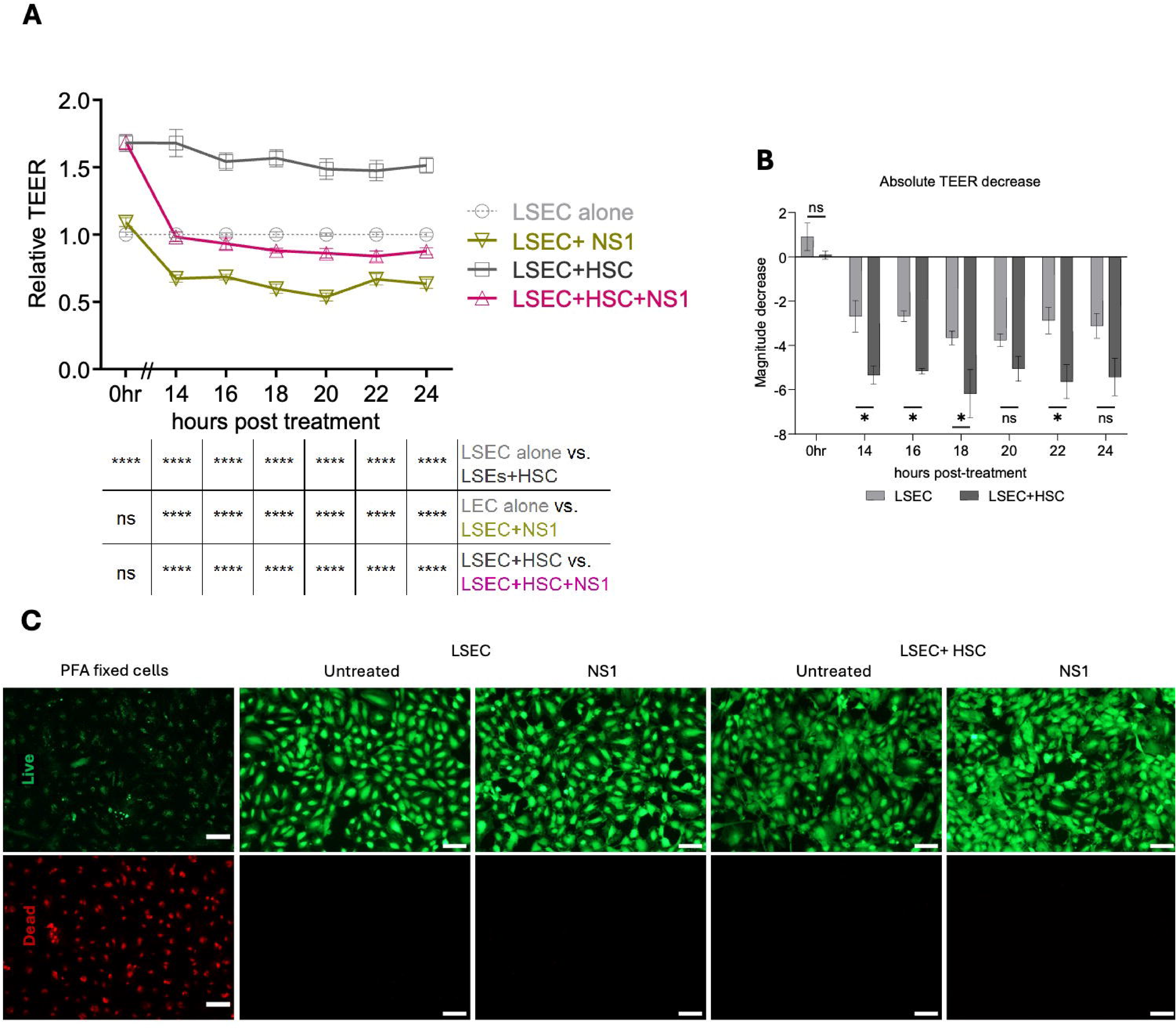
DENV-2 NS1 induces permeability in liver sinusoidal endothelial cells in non-contact co-culture: A) Transepithelial electrical resistance (TEER) measurements of non-contact co-cultured LSEC and HSC. Endothelial permeability was measured using TEER for 24 hours following treatment with 1 µg/ml DENV-2 NS1 at the indicated time points. B) NS1-dependent decrease in TEER for endothelial cells cultured alone or in the presence of pericytes is shown as an absolute magnitude decrease. C) Representative images of LSEC and LSEC+ HSC 2D cultured in medium alone or with 1μg/ml DENV-2 NS1. TEER values from three independent experiments, performed in triplicate, are plotted as the standard error of the mean. Statistical analysis was done using a two-way analysis of variance (ANOVA). *, P < 0.05; **, P < 0.01; ***, P < 0.001, ****, P < 0.0001. Scale bar, 100µm.

### DENV-2 NS1 treatment disrupts the HSC support of angiogenesis

Hepatic stellate cells (HSCs) have structural and functional support to liver sinusoidal endothelial cells (LSECs) including angiogenesis, maintain ECM composition, and regulate sinusoidal hepatic homeostatic conditions. (Friedman 2008, Hellerbrand 2013, Kostallari and Shah 2019, Kordes 2021). In pathology, HSC activate into fibroblast-like cells that produce extracellular matrix, express more contractile proteins, with increase in cell motility and contractility (Gandhi 2017, Schinagl et al 2021, Zhang et al 2021, You et al 2023). This characteristic is linked to tissue remodelling and fibrogenesis in viral hepatitis and liver fibrosis (Friedman 2008, Hintermann 2016, Amin 2022).

To assess the functional ability of HSC to support LSEC we performed an angiogenesis assay where the cells are co-cultured on top of Geltrex a gel-like matrix to promoting the formation 3D vessel-like network (Figure 2). As expected for cells displaying a pericyte nature, HSC enhanced the angiogenic capacity of LSEC in co-culture (Figure 2A i), improving the endothelial tube formation with significant increase in segment width and decrease in isolated branches length (Figure 2A ii-v). Treatment with NS1 disrupted the vessels-like structure in the co-cultures (Figure 2B), decreasing segment number and width, junction number, total network length and marginally increasing isolated branch length (Figure 2B i-v). To assess the dynamic of the NS1-mediated dysfunction, we conducted 24 h longitudinal imaging of co-cultured cells using confocal microscopy (Figure 2C). Analysis of the longitudinal angiogenesis assay revealed an overall significant decrease in HSC area (Figure 2D) and dynamic changes in endothelial-pericytes network over time with progressive decrease in network density (Figure 2E). Interestingly, The NS1-treated vessel-like structures exhibited increasing disassociation of pericytes over time (Figure 2C).

**Figure 2.**
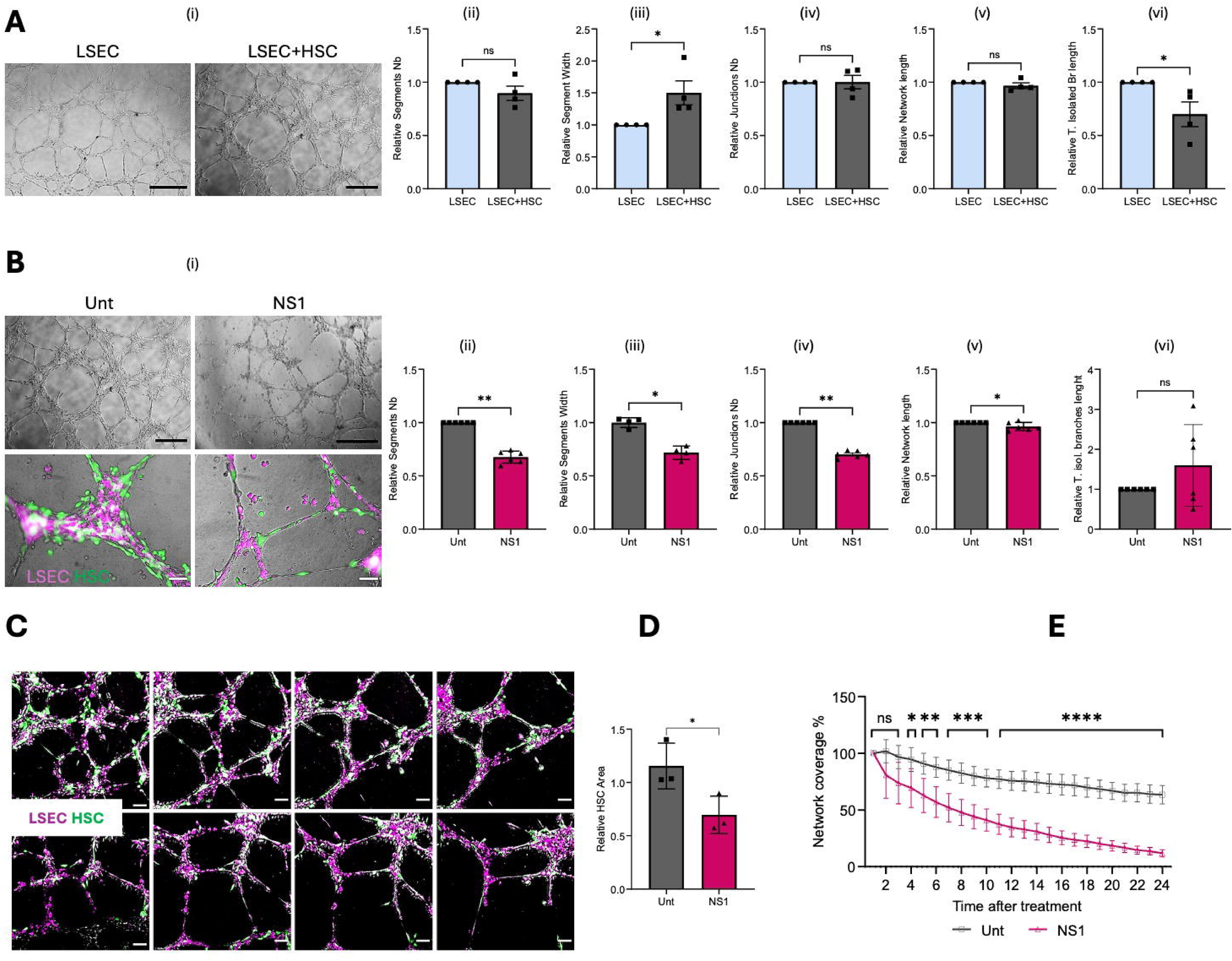
DENV-2 NS1 treatment disrupts endothelial angiogenesis: A- i) Representative images of forming vessel-like structures in 3D Matrigel of endothelial cells alone (A) and with HSC (B). Quantification of the number of segments (ii), the segment width (iii), the number of junctions (iv), total network length (v) and total isolated branches length (vi). Data were normalised to the mean of LSEC only and shown as the standard error of the mean. An unpaired two-tailed t-test was used for analysis. P** > 0.001, P****> 0.0001. Image scale bar 500µm. C) Representative images of LSEC (magenta) and HSC (green) tube-formation assay in 3D Matrigel with and without NS1. D) Quantification of the capillary-like structure coverage over time, and after 6 hrs (E). Data were normalised to the mean of untreated and shown as the standard error of the mean. Two-way ANOVA was used to analyse D, and one-way ANOVA to analyse E. P** > 0.001, P**** > 0.0001. Image scale bar 200µm.

These results evidence the pericyte-driven reduction in angiogenesis in NS1 treated co-cultures, indicating that pericyte drop-off may drive the diminished capacity of forming vascular networks.

### DENV-2 NS1 induces activation and differentiation of hepatic pericytes

Hepatic stellate cells (HSCs) are liver perivascular cells that fulfil pericyte functions alongside organ-specific roles, including vitamin A storage (Senoo 2007). HSC may become activated following pathological insult (e.g., hepatitis), exhibiting myofibroblasts phenotypical markers, extracellular matrix production, combined with increased proliferation, contractility, and motility (Iwaisako et al 2014). Tissue-resident pericytes normally maintain capillary network stability, endothelial survival and barrier homeostasis via physical contact and paracrine signalling (Greenhagh et al 2013, 2014). When pericytes differentiate into α-smooth muscle actin (αSMA)-expressing myofibroblasts following injury, they lose their capacity to stabilize endothelial networks—shifting instead toward a contractile, matrix-depositing phenotype that promotes vascular destabilization, increased permeability and microvascular rarefaction (Basile and Sutton 2012, Schrimpf et al 2012).

In the healthy liver, quiescent HSCs act as liver-specific pericytes within the space of Disse, maintaining in the basal extracellular matrix (ECM) scaffold and exchanging paracrine signals that preserve LSEC fenestration and low-resistance sinusoidal perfusion (Kam and McCommis 2022, Kostallari and Shah 2016, Marrone et al., 2016). Differentiation of HSC into myofibroblast-like cells resulted into dense fibrillar collagen deposition, vasoconstriction, LSEC defenestration and disorganized, immature sinusoidal remodeling (Berumen et al 2020, Qu et al 2024, Thabut and Shah, 2010).

In our previous study using endothelial–pericyte co-culture model, perivascular cells reinforce endothelial monolayer barrier function, however exposure to DENV non-structural protein 1 (NS1) induces pericyte dysfunction that abolishes their endothelial barrier-supporting capacity and amplifies microvascular hyperpermeability (Cheung et al 2020).

We hypothesise that differentiation of hepatic stellate cells into myofibroblasts-like cells may be responsible for their reduced vascular support function. Following NS1 treatment, HSC monolayer showed marked increase in the collagen-1A1 expression (Figure 3A) indicating increase extracellular matrix production. A similar pattern was detected in the expression of α-smooth muscle actin (αSMA) suggesting acquisition of contractile myofibroblast-like phenotype (Figure 3B, 3C i-iii). The NS1 treatment also resulted in an overall increase in Ki67 expression as shown by flow cytometry both in the overall population (Figure 3C i-iii and in combination with αSMA (Figure 3C), and by MTT assay (Figure 3D). These data show an overall differentiative and proliferative effect of DENV-2 NS1 treatment on HSC.

**Figure 3.**
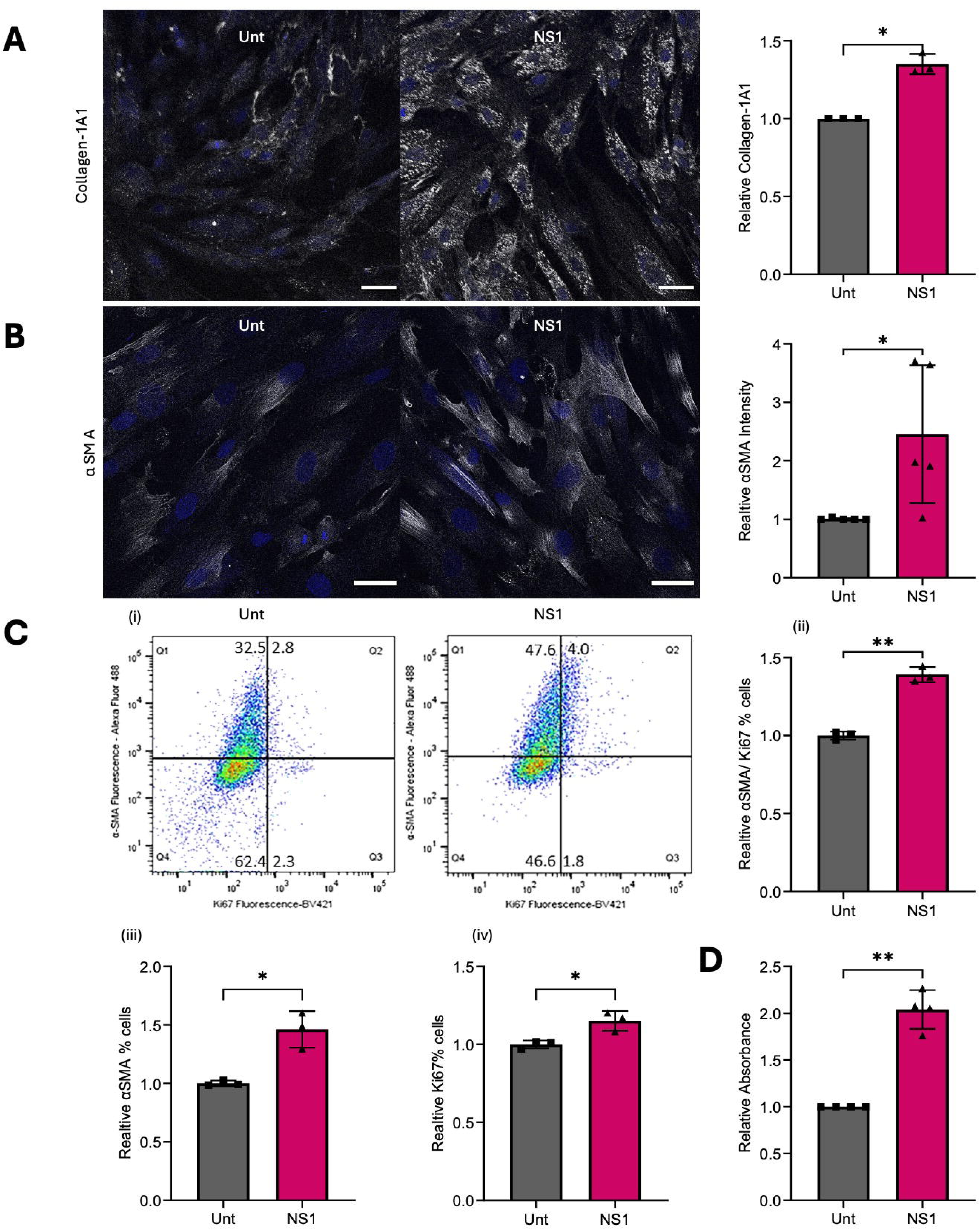
DENV2-NS1-induced HSC differentiation increased ECM production, proliferation and α**SMA expression:** Hepatic stellate cells (HSCs) were cultured in NS1-containing media or standard media, with the latter serving as the untreated control. A) Representative confocal images and quantification of collagen-1A1 staining. B) Representative confocal images and quantification of α-SMA. C) Flow cytometry analysis for α-SMA and Ki67-positive HSCs cultured with and without NS1. Data are normalised to the mean of untreated HSC and shown as the mean ± SD. unpaired two-tailed t-test (P** > 0.001, P****> 0.0001). The scale bar is 50 µm.

### DENV-2 NS1 treatment increases HSC cell motility but does not affect contractility

Pericytes are fully embedded in the basement membrane and quiescent in healthy capillaries. When they become activated, pericytes extend processes and become more motile (Bergers 2005, Pfister 2008), directing endothelial cell angiogenesis and proliferation (Antonelli-Orlidge 1989, Ozerdem 2003).

We have previously examined Saphenous vein pericytes (SVPs) directed migratory capacity after NS1 treatment using scratch assay evaluating "wound" closure after manual disruption of the cell monolayer, DENV-2 NS1 concentrations up to 1µg/mL did not affect SVP pericyte migration compared to the untreated control (Cheung 2020). To determine if there are tissue-specific effects of NS1 treatment on HSC spontaneous cell motility; we performed live imaging of low confluence HSC every 10 minutes for 12 hours and then analysed the individual cell movement using Celltraxx, an automated cell tracking tool (Figure 4). TGFb treatment was used as a positive control of HSC differentiation, having been previously reported as inducing myofibroblast-like phenotype in HSC (Carson et al., 2021; Chiabotto et al., 2021).

**Figure 4.**
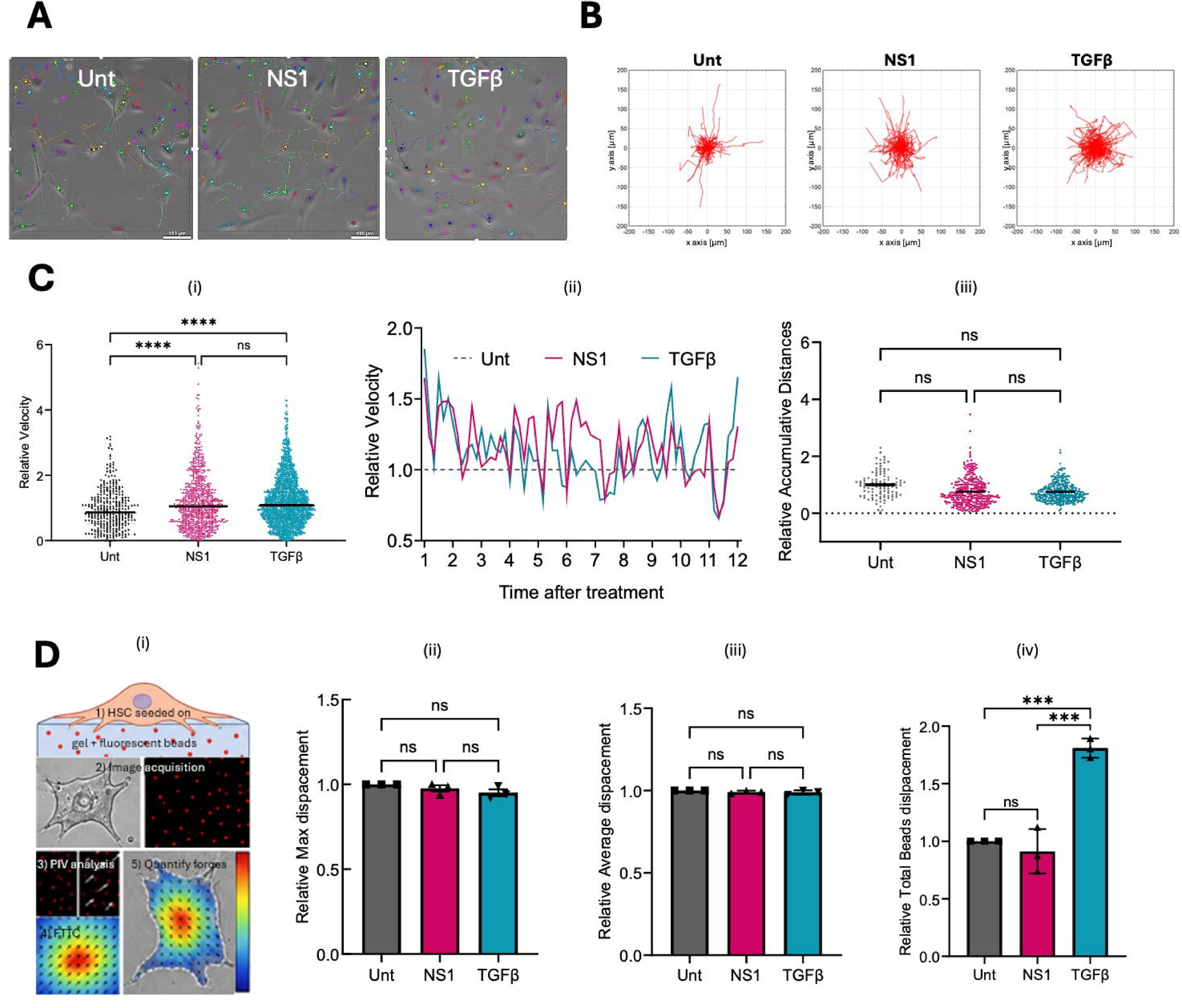
DENV2-NS1 induced HSC differentiation and increased cell Motility: Hepatic stellate cells (HSCs) were cultured in NS1- or TGFβ-containing media or in standard media, with the latter serving as the untreated control, and were imaged every 10 minutes for 12 hours. A) Schematic experimental flow. B) Representative migration tracks (all tracks forced to originate at coordinate 0,0). C) (i) relative velocity, (ii) velocity over time for 12 hours, (iii) relative accumulative distances. Images were taken every 10 minutes for 12 hours, and the Celltraxx ImageJ plugin tools were used for analysis. Small dots represent the measurements of individual cells. D) Traction force microscopy, two images per second were taken to capture the beads’ displacement. PIV, FTTC ImageJ plugin tools were used for analysis (i) schematic experimental and analysis procedure, (ii) average, (iii) maximum and (iv) total beads’ displacement. Data were normalised to the mean of untreated LSECs and presented as mean ± standard deviation. GraphPad Prism software was used for statistical data analysis. One-way ANOVA (P** > 0.001, P****> 0.0001).

To quantify the collective cell motilty we used Celltraxx, the semi-automated ImageJ plugin tool to track the trajectory of HSC as single cells (Figure 4A). Figure 4B shows a representative trajectory tacking of an individual HSC within the untreated, NS1 and TGFβ treated sample, indicating different migratory behaviour with increased motility in NS1 and TGFβ treated HSC, as compared with the untreated cells.

Moreover, NS1 and TGFβ treatment markedly increased the HSC velocity (Figure 4C i), with the velocity remaining consistently higher in treated cells (Figure 4C ii), in comparison with the untreated controls. However, the treatment with the NS1 and TGFβ showed no effect on the accumulative distances travelled by the cells (Figure 4C iii).

Next, we performed traction force microscopy analysis to measure the effect of treatment in the displacement of beads embedded within the hydrogels, as a measure of cell contractility (Figure 4D i). The results revealed no significant changes in the average and max beads displacement following treatment with NS1 and TGFβ compared with the untreated HSC (Figure 4D ii, iii). However, TGFβ treated cells uniquely displyed marked increase in the total bead displacement (Figure 4D iv). While some studies reported that TGF-β can enhance directional wound closure in immortalized human HSCs (LX-2) via Parkin-mediated mitophagy (Lee et al 2023), single cell tracking of cumulative distance travelled measures basal random motility (chemokinesis) rather than directional chemotaxis toward a wound gradient—explaining why TGFβ induce motile and contractile myofibroblast-like without increasing total path length.

These findings demonstrated an effect of NS1 on HSC mobility but no changes in contractility, as opposed to TGFβ which affected both characteristics.

### Multicellular liver spheroid cultures containing hepatic stellate cells and liver sinusoidal endothelial cells

The use spheroids 3D in-vitro models have recently increased due to the high demand of physiologically relevant model recapitulating the *in vivo* tissue specific characteristics and complexity (Pampaloni 2007). Spheroid 3D cultures are simple, reproducible and physiologically relevant and do not require additional extracellular matrix scaffolds and hydrogel systems (Friedrich 2009, Kunz-Schughart 2004). However, the application of multicellular and specifically microvascular spheroids to the study of dengue is still unreported to date. We combined a total of 50k cells primary human microvascular liver cells (4:1 LSEC: HSC) in a low adhesion BIOFLOAT™ 96-well plate and observed a rapid formation of spherical 3D structures (Figure 5A). Morphological images of the liver spheroids shown in figure B). The spheroids expressed endothelial and hepatic stellate markers Ve-cadherin and Neural/glial antigen 2 (NG2) respectively (Figure 5C). Longitudinal live imaging of the spheroids showed morphological and structural stability for 48 hours (Figure 5D).

**Figure 5.**
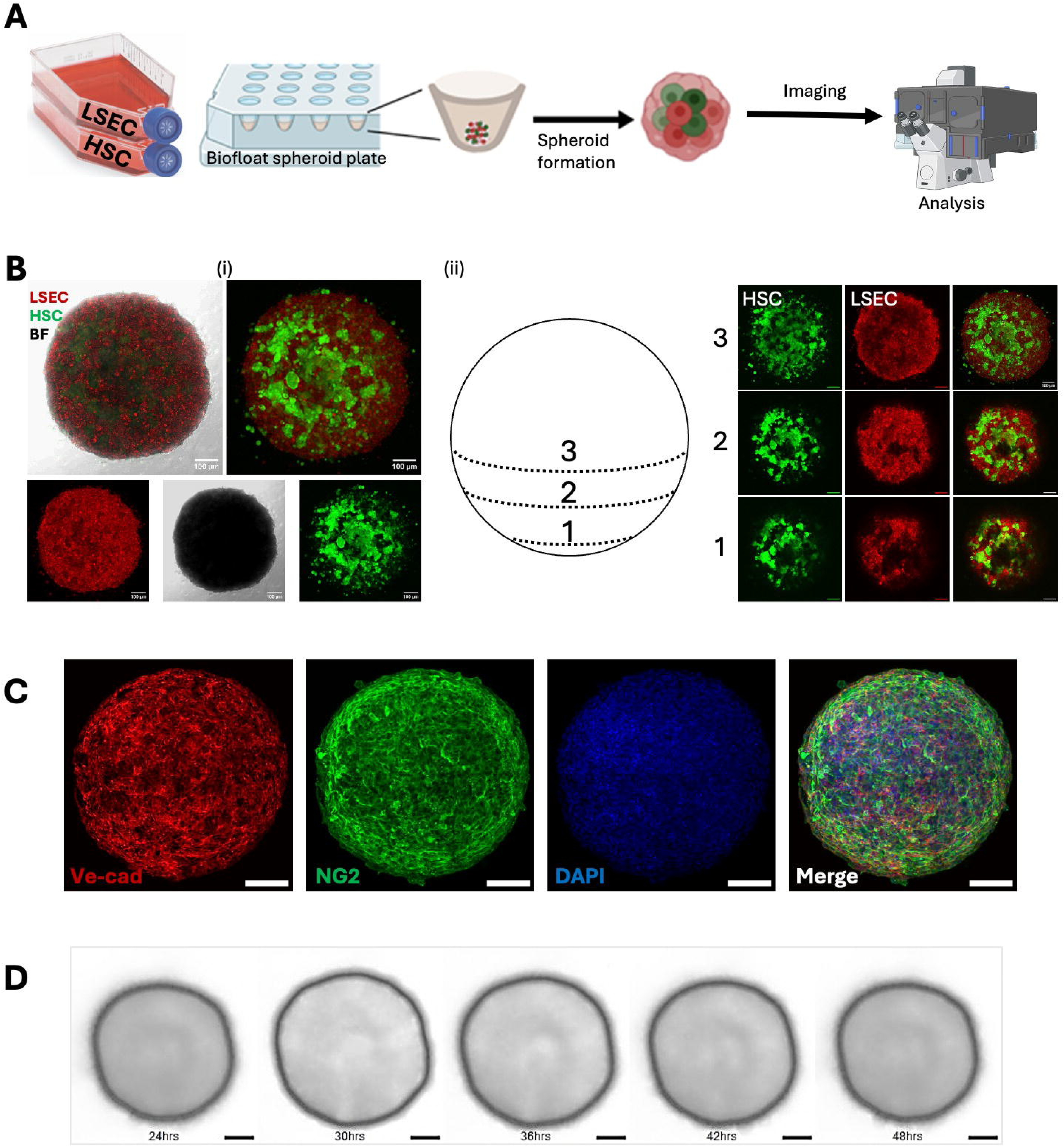
Formation of multicellular liver spheroids: A) Schematic diagrams showing the procedure for multicellular liver spheroid formation. B) i) Representative maximum projection fluorescence images of liver spheroids composed of hepatic Stellate Cells (HSC) in green and Liver Sinusoidal Endothelial Cells (LSEC) in red. Schematic image of spheroid slices taken at 20% (slice 1), 40% (slice 2), and 60% (slice 3) position relative to the base of the slide (0%); 60% represents the maximum imaged depth based on microscope limitations and not the top of the spheroid. C) Representative confocal images of 48 hrs spheroids stained with Ve-cadherin (red) and NG2 (green) to mark LSECs and HSCs, respectively. D) Longitudinal dynamics visualisation of liver spheroid morphological changes during 48 hours of culture. Scale bar: 100 µm.

### Effect of DENV-2 NS1 treatment on liver spheroids morphological characteristics

Morphological assessment of liver spheroid following 24 hours of NS1 treatment showed no changes in spheroid’s area, aspect ratio, roundness and circularity upon DENV-2 NS1 exposure (Figure 6 Ai-v). Longitudinal imaging of the spheroids post-treatment revealed a decrease in spheroid circularity throughout the treatment period in response to NS1 treatment, with significant peaks at 14, 19, and 20 hours (Figure 6vi).

**Figure 6.**
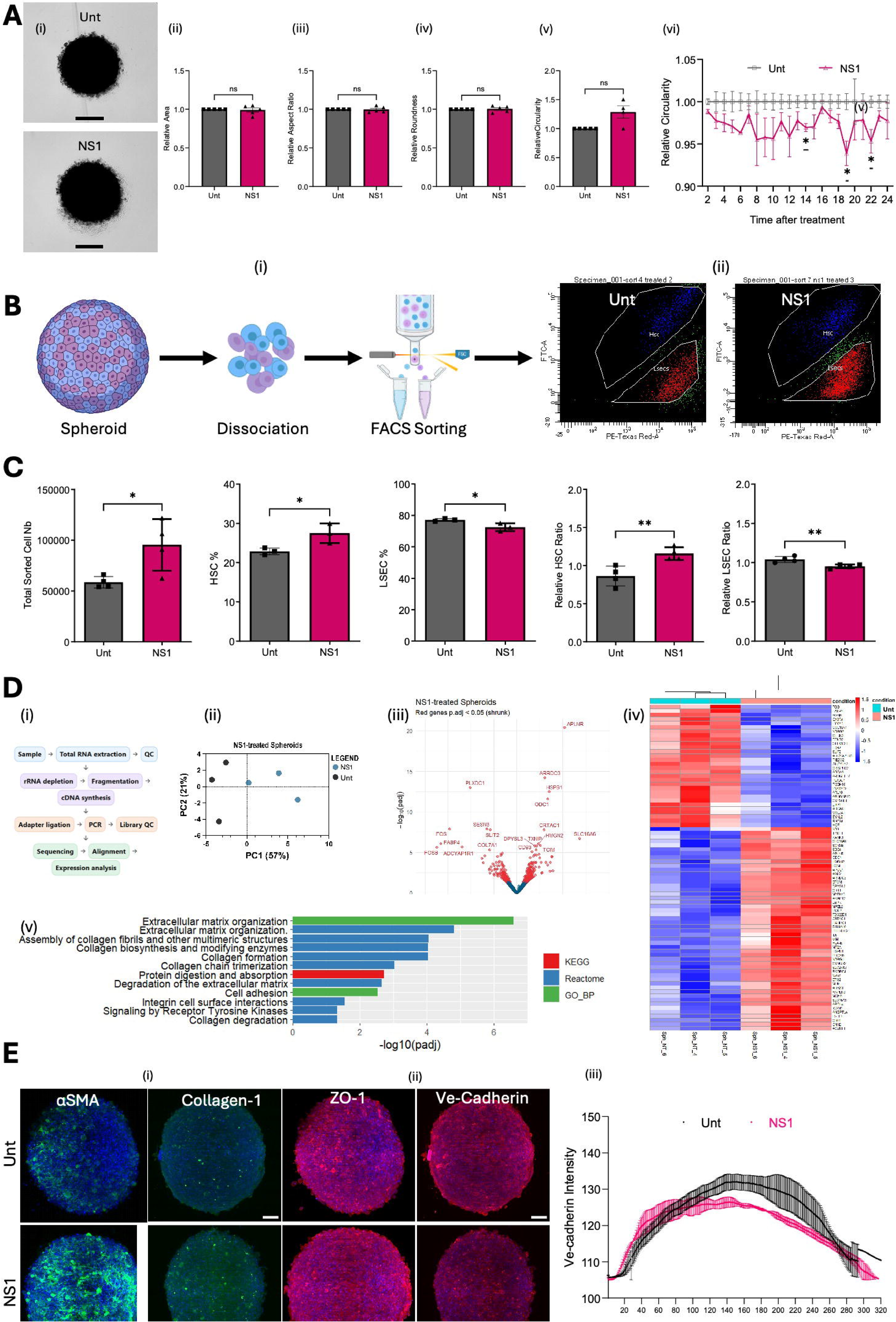
Transcriptomics analysis reveals NS1-dependent changes in cell-cell and cell-matrix adhesion pathways: A) Representative brightfield images of liver spheroids i). Morphological analysis of ii) area, iii) aspect ratio, iv) roundness, v) circularity and vi) longitudinal circularity of 24-hour-treated liver spheroids. B) Schematic of spheroid’s dissociation and sorting procedure. C) i) Schematic of total RNA seq procedure, ii) representative gating and sorting strategy. B) cell sorting analysis i) relative number of sorted HSC, ii) number of sorted LSEC, iii) HSC and iv) LSEC ratio within the liver spheroids. C) i) Overview of RNA-Seq protocol and data analysis procedure. ii) Principal Component Analysis (PCA) plot of control (Unt: Mock) and NS1-treated (NS1) spheroids (N = 3). iii) Volcano plot showing all significantly differentially expressed genes. iv) Heatmap of selected differentially expressed genes. v) (DEGs) in NS1-treated compared to untreated spheroids. D) Bar plot of KEGG pathway terms significantly enriched in NS1-treated spheroids, relative to untreated. For DEGs and enriched terms, significance values are adjusted for multiple testing using the Benjamini-Hochberg method (padj < 0.05). blue=upregulated and red=downregulated). E) Representative light-sheet maximum projection images of pericytes differentiation markers αSMA and Cpllagen-1A1 i), endothelial junction markers ZO-1 and Ve-cadherin-stained liver spheroids ii) quantification of Ve-cadherin intensity iii). The scale bar 200µm A and 100µm E. The data were normalised to the mean of the untreated spheroids and shown as the mean ± SD. unpaired two-tailed t-test. Two-way ANOVA was used to analyse B. (P** > 0.001, P****> 0.0001).

### NS1 induce HSC proliferation and disrupts liver endothelial junctions in 3D liver spheroids

The secreted non-structural protein 1 (NS1), plays a key role in severe dengue pathogenesis by inducing vascular leakage, endothelial dysfunction, and liver injury (Beatty 2015). Moreover, circulating NS1 compromises endothelial barrier integrity by inducing Ve-cadherin redistribution and internalization disrupting tight junctions’ proteins such as zonula occludens-1 (ZO-1), degrading the endothelial glycocalyx resulting in increasing vascular permeability without inducing cell death (Puerta-Guardo 2016; Glasner 2018). To assess the cell proliferation changes in spheroids following NS1 treatment, we pre-stained the cells prior to spheroids formation, cultured them for 24 hours and treated for extra 24hours. The treated spheroids were dissociated, and sorted cells were then counted and analysed. NS1 treatment increased the total cell number and simultaneously the initial cell ratio is disrupted with HSC ratio increased and the LSEC ratio is significantly decreased following the NS1 treatment compared with the untreated spheroids. To investigate the changes that occurring at molecular level in microvascular liver spheroids following NS1 treatment, RNA was extracted from total RNA sequencing (RNA-seq) was performed (Figure 6i). Principal component analysis (PCA) showed a clear clustering of the samples (Figure 6ii). Transcriptomic analysis identified a total of 428 differentially expressed genes (DEG) in NS1 treated spheroids, as compared to controls, of which 246 were upregulated and 182 were downregulated genes (Figure 6iii) confirmed by a heatmap (Figure 6iv), displaying the differentially expressed genes in the two groups. Heatmap and pathway enrichment analysis (Figure 6v) indicated significant changes in genes related to ECM organization and remodelling, collagen production and deposition, cell adhesion and cell surface interactions (Figure 6Ciii). The identified genes involved in cellular growth and, in pericytes guidance during angiogenesis, genes associated with response to oxidative and metabolic stress (Xu 2023, Zhou 2024, Sun 2025).

We performed immunostaining of the 3D liver microvascular spheroids, followed by clearing and light-sheet imaging. As expected, the treated spheroids presented an increase in expression of αSMA and Collagen-1A1 (Figure 6Ei) indicating HSC differentiation status. The spheroids showed strong expression of ZO-1 a tight junction marker and Ve-cadherin, an endothelial junction protein both are involved in barrier function, and (Figure 6Eii). NS1 treatment resulted in an overall increase in Ve-cadherin fluorescence (Figure 6Eiii). Indeed, Ve-cadherin expression was higher throughout the thickness of the spheroid, indicating a systemic change this observation is supported by an increase in α-smooth muscle actin and collagen-1a1 expression, as compared with the untreated spheroids also suggesting activation of pericytes.

The data from this study collectively suggest that NS1 induced activation of pericytes, associated with endothelial barrier dysfunction and overall structural instability of the 3D co-cultures.

These results demonstrate that 3D spheroid cultures of liver endothelial cells and pericytes respond to DENV-2 NS1 treatment by altering their surrounding matrix and modifying their reciprocal interactions. The data from this study collectively suggest that NS1 induced activation of pericytes, associated with endothelial barrier dysfunction and overall structural instability of the 3D co-cultures.

## Discussion

Severe Dengue is characterized by body-wide hemorhage and plasma extravasation (Daniel et al 2002, Alexander et al, 2011, Malavige & Ogg, 2017; Wilder-Smith et al., 2019) with liver involvement frequently acting as an early common contribution to disease severity. in severe dengue has been reported in many studies (Seneviratne et al., 2006, Leowattana and Leowattana, 2021). Associated hepatic complications ranging from elevated liver enzymes, jaundice, ascites formation, to acute liver failure in rare cases (ref). Although histological findings have long suggested a vascular dysfunction component, evidenced by blood extravasation and signs of ischemia (Leowattana and Leowattana 2021, Giri et al., 2024)—the underlying cellular mechanisms have not been fully characterised and studied *in vitro*. In this study, we identified a severe dysfunction within liver-specific microvasculature, manifesting as a hyperpermeable barrier and defective angiogenesis originating from an impaired interaction between cells in the liver perivascular niche. Specifically, while hepatic pericytes (hepatic stellate cells, HSCs) were able of supporting liver sinusoidal endothelial cell (LSEC) barrier integrity and angiogenic functions in both 2D and 3D co-culture models, treatment with DENV-2 NS1 resulted in their activation and differentiation, which was associated with increased proliferation, motility, and expression of contractile and extracellular (ECM) proteins.

Previous work has identified several mechanisms secreted viral NS1 drives endothelial dysfunction and vascular hyperpermeability including cytokine-driven inflammation and immune-mediated pathways (Martina, 2009, Puerta-Guardo 2016, Malavige, 2017). Circulating viral protein NS1 directly compromises endothelial barrier integrity across several organs, including the liver (Beatty et al 2015, Modhiran et al., 2015, Puerta-Guardo et al., 2019) by inducing Ve-cadherin redistribution and internalization, disrupting tight junction proteins such as zonula occludins-1, and degrading the endothelial glycocalyx, thereby increasing vascular permeability without inducing cell death (Puerta-Guardo et al 2016, Glasner 2018). Building on our previous work highlighted a crucial role for perivascular cells in NS1-mediated vascular dysfunction (Cheung 2020), we present a previously undescribed role for hepatic stellate cells in supporting liver endothelial cell function and identify HSC-dysfunction as a driver of NS1-dependent liver microvascular dysfunction. Indeed, our trnasendothelial electrical resistance (TEER) measurement showed a 20-30% absolute decrease in endothelial barrier integrity in non-contact coculture compared to endothelial monoculture following NS1 treatment suggesting paracrine signalling-mediated endothelial leakage with no cellular death involvement.

Under physiological conditions HSCs act as hepatic pericytes that play principal a role in stability in maintaining liver microvascular stability, regulating extracellular matrix homeostasis and supporting sinusoidal endothelial functions (Kordes 2012). However, following during tissue injury or inflammation, hepatic pericytes become activated and differentiate into motile myofibroblast-like cells secreting ECM component and pro-inflammatory cytokines, resulting in endothelial dysfunctions (Dewidar 2019, Agarwal 1999, Chaturvedi 2000).

In this study, we detected an increase in hepatic pericytes motility, alongside upregulation of collagen-1a1 and α-SMA, reflecting active ECM remodelling, cytoskeleton organisation and the acquisition of contractile and motile properties associated with tissue remodelling and a fibrogenic response. Furthermore, the observed increase in proliferation—a assessed using Ki67 staining and MTT assays—highlights an active role for activated hepatic pericytes in propagating local injury and inflammatory responses. Together these novel findings demonstrate how activated hepatic pericytes intensify endothelial leakage in severe dengue.

In addition to supporting endothelial angiogenesis (Cheung et al 2020, Brown et al 2026). Here we observed enhanced endothelial tube forming when endothelial cells co-cultured with hepatic pericytes as evidenced by increased segment width and reduced isolated branch length. However, treatment with DENV-2 NS1 for 6 hours significantly impaired these vascular structures, leading to decreases in segment number, segment width, junction count, and total network length, while isolated branch length slightly increased. Longitudinal imaging over 24 hours further revealed a sustained reduction in network density in NS1-treated co-cultures. Crucially we captured increase of hepatic pericytes motility and physical detachment from formed vessels-like structures, suggesting that vascular regression is driven by disrupted cellular interactions as activated hepatic pericytes differentiate into motile myofibroblast-like cells.

To further examined these multicellular dynamics in physiologically relevant system, we used 3D spheroid which serve as simple, reproducible models for mimicking *in-vivo* tissue characteristics and complexity (Pampaloni, 2007, Friedrich, 2009; Kunz-Schughart, 2004). Although induced pluripotent stem cells (iPSC)-derived organoids show promise for studying liver complications in dengue infection, their utility is hindered by lengthy two-month protocols, the use of Matrigel, the immaturity of hepatocyte-like cells and absence of key non-parenchymal liver populations (HSC and LSEC), which reduces cellular complexity. By generating scaffold-free 3D spheroids composed of crucial non-parenchymal liver cell types—LSEC and HSC—without exogenous ECM, we enabled optimal cell-cell interactions and captured dynamic cellular responses following NS1 treatment. Longitudinal spheroid live imaging revealed disrupted cellular organization decreased the spheroids circularity after NS1 exposure. Light-sheet microscopy images showed an increase in hepatic pericyte markers αSMA and Collagen-1A1. with disruption in the endothelial cellular junction ZO-1 and Ve-cadherin both of which are involved in maintaining barrier stability further quantification image analysis demonstrated the reduction of the Ve-cadherin expression. Notably, the ECM findings in the imaging observation and RNA-seq of the 3D model align with our pericytes monoculture differentiation results, while disrupted junctions confirm our 2D co-culture angiogenesis findings and likely explain the increased cell yield upon spheroid dissociation during flowcytometry, which revealed an increased total cell number and higher ratio of hepatic pericytes—further confirming NS1-induced pericyte proliferation.

Collectively, the data from this study demonstrate that NS1-mediated hepatic pericyte activation, proliferation and myofibroblastic differentiation are directly associated with liver endothelial dysfunction. The reduction in non-contact co-culture TEER, impaired angiogenic network formation, pericyte detachment, and loss of Ve-cadherin indicate a profound instability of endothelial function driven by the activation of hepatic pericyte in the liver perivascular niche.

## Funding information

This research was funded by MRC grant MR/X009203/1. For the purpose of Open Access, the author has applied a Creative Commons Attribution (CC BY) public copyright licence to any Author Accepted Manuscript version arising from this submission.

**Table 1.** FunGi solution.

| **Component** | **Vol or weight for 220ml** | **Final concentration** |
|---|---|---|
| Glycerol | 110 ml | 50% (v/v) |
| dH_2_O | 20 ml | 9.4% (v/v) |
| Tris | 2.2 ml | 10.6 mM |
| EDTA | 440 µl | 1.1 mM |
| Fructose | 50 g followed by 49 | 2.5 M |
| Urea | 33.1 g | 2.5 M |

